# Molecular architecture of insulin granule release sites governs fusion competence

**DOI:** 10.64898/2026.12.08.772273

**Authors:** Santiago Echeverry, Jan Saras, Emmanuel Chadeuf, Sebastian Barg

## Abstract

Hormone secretion by exocytosis depends on specialized release sites where secretory granules dock, prime, and fuse with the plasma membrane, yet their molecular organization remains poorly understood. Here, we used quantitative and single-molecule imaging in living cells to determine the stoichiometry, assembly dynamics, and nanoscale organization of 15 exocytotic proteins at individual insulin granule release sites. Granule-rich membrane domains were enriched in exocytotic and active-zone proteins, whereas analyses of individual docking sites revealed both pre-existing organization and post-docking maturation. Quantitative protein counting revealed tens of Syntaxin, Munc18, and VAMP2 molecules at release sites but only a few copies of priming and active-zone proteins. Release-competent granules formed a subset of docked granules selectively enriched in Munc13, Liprinα1, and RIM proteins relative to non-fusing granules. Live-cell single-molecule imaging further revealed a hierarchical organization, with SNARE proteins concentrated centrally and priming and active-zone proteins distributed progressively farther from the granule. Together, these findings identify release sites as dynamically assembled molecular domains whose molecular architecture shapes fusion competence.

## Introduction

Regulated exocytosis enables the rapid release of hormones, neurotransmitters, and other signaling molecules in response to physiological stimuli. In neurons and endocrine cells, secretion occurs at specialized membrane domains where secretory vesicles dock, undergo molecular maturation, and ultimately fuse with the plasma membrane. In neurons, these domains correspond to active zones that organize vesicle release and couple exocytosis to calcium influx^1^. Similar assemblies of exocytotic proteins have been identified in endocrine cells, including pancreatic β-cells, where insulin granules preferentially fuse at defined membrane locations enriched in components of the secretory machinery^2–4^. Disruption of these protein assemblies impairs secretion, indicating that vesicle release depends not only on vesicle availability but also on the organization of the underlying exocytotic machinery^5,6^. Although the molecular components required for membrane fusion have been extensively characterized, how they are assembled and organized at individual release sites in living cells remains poorly understood.

Central to exocytosis is the assembly of the SNARE proteins Syntaxin, SNAP25 and VAMP into a four-helix bundle that bridges the vesicle and plasma membranes and drives membrane fusion^7–9^. Syntaxin function is regulated by the Sec1/Munc18 protein Munc18, whereas the priming factors Munc13 and CAPS promote the formation of fusion-competent SNARE complexes^10–16^. Fusion is triggered by Ca²⁺ binding to the vesicular Ca²⁺ sensor Synaptotagmin, thereby coupling exocytosis to local calcium influx^17,18^. Following exocytosis, NSF and its cofactor αSNAP disassemble SNARE complexes, allowing their components to be recycled for subsequent rounds of secretion^19,20^. In addition, scaffold proteins including Liprinα, RIM and ELKS contribute to the organization of release-site architecture and facilitate the coupling of secretory vesicles to voltage-gated calcium channels^21–31^. Together, these proteins coordinate vesicle docking, priming, fusion and recycling.

Although docking is a prerequisite for exocytosis, only a subset of docked granules undergoes fusion upon stimulation^32,33^. This indicates that release competence depends on additional molecular maturation steps, often referred to as priming, that increase release probability by promoting the assembly of fusion-competent exocytotic machinery at the docking site^32,34^. Previous studies have shown that fusion-competent vesicles differ from non-fusing docked vesicles in their mobility, responsiveness to calcium, and association with key exocytotic proteins^35–39^. These observations suggest that release probability is determined, at least in part, by the molecular composition and organization of the machinery assembled at individual docking sites. However, it remains unclear how this machinery is assembled, how its molecular composition changes during granule maturation, and which organizational features distinguish fusion-competent from non-fusing docked granules.

Pancreatic β-cells provide a powerful model for addressing these questions. Insulin granules are relatively large, long-lived organelles that can be visualized and tracked individually in living cells using total internal reflection fluorescence (TIRF) microscopy. Their slow dynamics allow docking, priming and fusion to be studied at the level of single granules, while the conserved exocytotic machinery permits direct investigation of mechanisms likely shared across neuroendocrine cell types^40–46^. Moreover, insulin secretion depends critically on the generation of release-competent granules and is therefore well suited for investigating the molecular basis of release-site function.

Here, we combine quantitative and single-molecule imaging in living cells to determine protein copy numbers, assembly dynamics, and the nanoscale organization and mobility of exocytotic proteins at individual insulin granule release sites. By systematically analyzing 15 proteins spanning the core fusion machinery, priming factors, and active-zone scaffolds, we establish a quantitative molecular framework for the assembly and organization of release sites in living β-cells. We identify selective enrichment of priming and scaffold proteins at release-competent granules, distinct recruitment dynamics among release-site components, and a hierarchical nanoscale organization of the exocytotic machinery. Together, these findings reveal how molecular architecture at release sites shapes vesicle release probability.

## Results

### Quantification of protein composition of docked and primed insulin granules

We quantified the molecular composition of individual insulin granule docking sites in INS1 cells by TIRF microscopy. Secretory granules were labelled with neuropeptide Y-mCherry (NPY-mCherry) and protein components of the secretory machinery were tagged with EGFP (Fig 1A). Individual granules docked at the plasma membrane appeared as diffraction-limited puncta, these sites often colocalized with puncta or local enrichment of the labeled protein (Fig 1B). We quantified this granule-associated protein enrichment by determining the average excess fluorescence at the granule, relative to the surrounding membrane (ΔF). These values were then converted into molecular copy numbers by calibration against single EGFP molecules that were imaged in the same way (Fig 1C-E, see Methods for details). To distinguish primed granules (*exocytosis*) from those that were merely docked and did not respond to stimulation (*failure*), cells were depolarized using elevated K^+^ (75 mM) to evoke voltage gated Ca^2+^ influx and exocytosis (Fig 1F). During exocytosis, SNARE proteins were rapidly lost from the docking site, while several active-zone proteins remained concentrated at or near the docking site during observation period. We then compared protein copy numbers at granules that underwent exocytosis with those that remained docked after stimulation (Fig 1G-H). Syntaxin, VAMP2 and Munc18 were among the most abundant proteins at docking sites, with copy numbers approaching ∼50 molecules per granule. Syntaxin and Munc18 abundance did not differ between exocytotic and non-fusing granules, whereas VAMP2 abundance differed significantly between the two populations. Because the EGFP tag of VAMP2 resides within the acidic granule lumen, its fluorescence increases upon exocytosis as the granule lumen neutralizes (Fig 1G). The pre-exocytotic copy number shown in Fig 1H is therefore underestimated. After accounting for this effect, we estimated 41 ± 4 VAMP2 molecules per granule (mean ± SEM). Proteins associated with vesicle priming were considerably less abundant. Exocytotic granules contained 6 ± 1 Munc13 molecules at their docking sites, compared with 2 ± 1 molecules at non-fusing granules. CAPS2 accumulated to 8 ± 1 molecules per docking site, but, in contrast to Munc13, did not differ between exocytotic and non-fusing granules.

**Figure 1.**
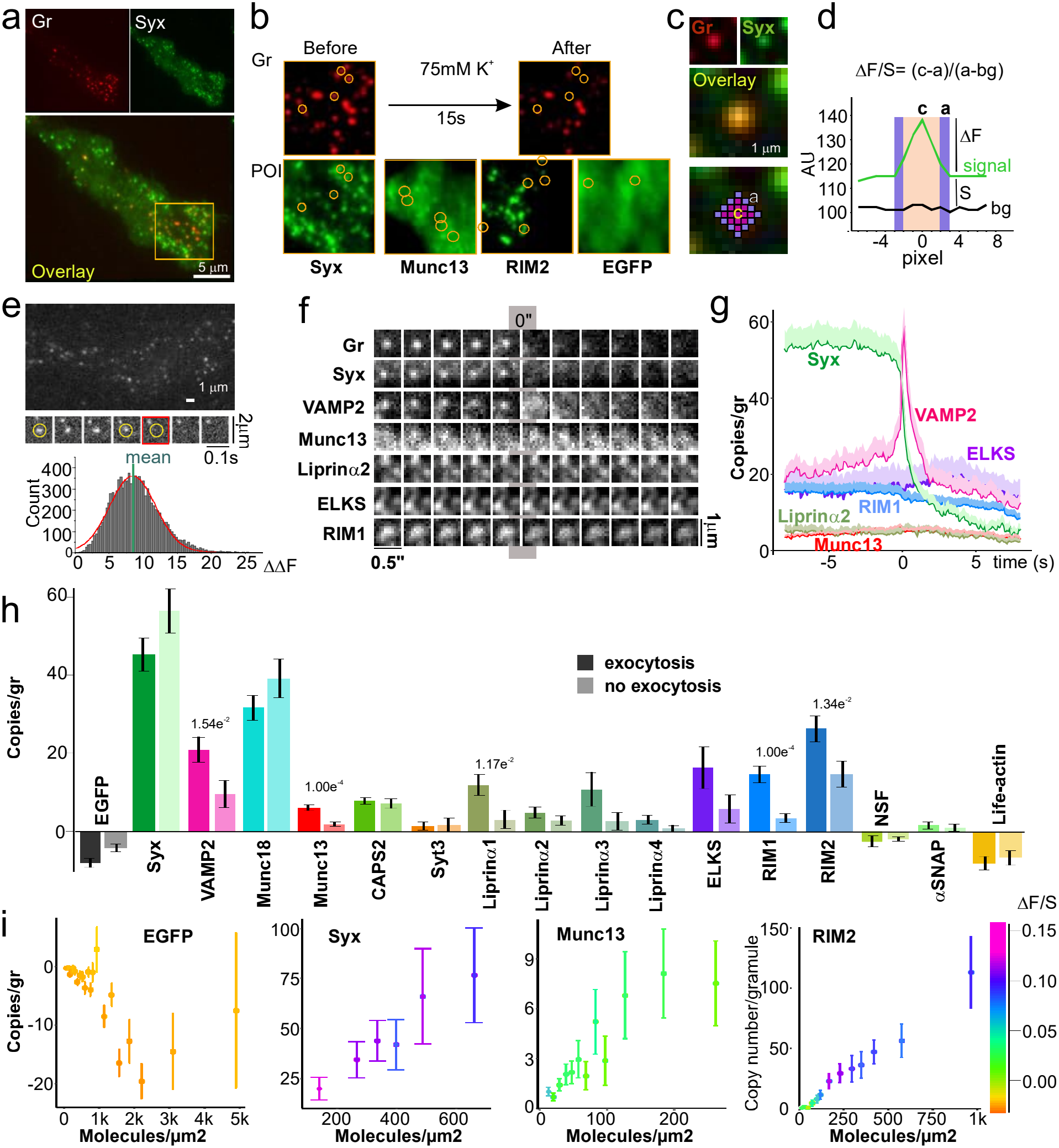
Molecular composition of insulin granule release sites. **A.** Representative image of a cell footprint showing insulin granules labelled with NPY-mCherry (Gr, red), Syntaxin (Syx, green), and the overlay. **B.** Exocytosis was triggered by a 15-s membrane depolarization with 75 mM K^+^. Granule release sites are indicated by yellow circles (events) and shown for representative proteins of interest (POIs), including Syntaxin, Munc13, RIM2, and EGFP. **C.** Representative docked granule (red), Syntaxin cluster (green), and overlay at the granule docking site. The regions labelled *c* and *a* indicate the central and annular regions, respectively, used for fluorescence quantification. **D.** Definition of ΔF/S and representative line profile of the protein fluorescence in C, illustrating the relationship between the central (*c*), annular (*a*), and background (*bg*) signals. **E.** Representative single-molecule EGFP calibration. Top: INS1 cell expressing low-density Syntaxin-EGFP; scale bar, 1 μm. Middle: frames showing ΔF for a single EGFP photobleaching step; scale bar, 2.3 μm. Bottom: histogram of fluorescence changes (ΔΔF) associated with single-molecule photobleaching steps recorded on one experimental day and fitted with a Gaussian. **F.** Representative image sequences of exocytotic granules aligned to the release moment (t=0 s), showing granules (Gr) and the associated proteins Syntaxin (Syx), VAMP2, Munc13, Liprinα2, ELKS, and RIM1. Scale bar, 1.2 μm. **G.** Time courses of molecular copy number (mean ± SEM) aligned to the release moment (0 s) for exocytotic granules and the proteins shown in F. **H.** Molecular copy number (mean ± SEM) at the release moment for exocytotic granules (events) and corresponding non-fusing granules (failures). Statistical comparisons were performed using pairwise permutation tests. Sample sizes: EGFP (cells(c)=129, events(e)= 327, failures(f)= 327 granules), Syx (c=49, e=104, f=105), VAMP2 (c=50, e=166, f=173), Munc18 (c=50, e=147, f=147), Munc13 (c=50, e=188, f=188), CAPS2 (c=49, e=113, f=113), Syt3 (c=60, e=158, f=134), Liprinα1 (c=59, e=134, f=134), Liprinα2 (c=50, e=166, f=166), Liprinα3 (c=59, e=153, f=153), Liprinα4 (c=60, e=182, f=182), ELKS (c= 70, e=164, f=164), RIM1 (c=60, e=182, f=206), RIM2 (c=60, e=202, f=202), NSF (c=70, e=129, f=130), αSNAP (c=40, e=79, f=73), and LifeAct (c=50, e=188, f=188). **I.** Copy number (mean ± SEM) plotted against local molecular density for EGFP, Syx, Munc13, and RIM2. Data were binned in groups of 15 granules according to local molecular density, and the color of each bin represents its corresponding ΔF/S value. Plots for the remaining proteins are shown in Fig S2B.

Among active-zone scaffold proteins, exocytotic granules contained fewer than 15 molecules of Liprinα1–4, whereas ELKS and RIM1 or −2 were more abundant, with >15 molecules per docking site. Notably, Liprinα1, RIM1 and RIM2 differed between exocytotic and non-fusing granules. Thus, granules competent for stimulus-evoked exocytosis are distinguished not by a uniform increase in docking-site proteins, but by differences in the abundance of a specific subset of proteins.

We then asked how the docking-site associated copy number of a protein depended on the density of the protein in the surrounding area. For each granule, we plotted the number of molecules at the docking site against the density of presumably unbound molecules in the surrounding membrane (molecules µm^−2^; Fig 1I). Soluble EGFP gave slightly negative copy numbers (i.e. exclusion), presumably because part of the TIRF-excited cytoplasmic volume is occupied by the granule; this effect was more pronounced at higher expression levels. By contrast, Syntaxin, VAMP2 and Munc18 showed strong to intermediate enrichment at docking sites that remained relatively stable over a broad range of local expression levels, approaching saturation at ∼500– 1,000 molecules µm^−2^. Munc13 was saturated at substantially lower surrounding densities (<300 molecules µm^−2^) and reached an apparent plateau of 5–6 molecules per docking site at ∼100 molecules µm^−2^. CAPS2 showed similar behavior but reached a higher plateau of ∼12 molecules at a surrounding density of ∼150 molecules µm^−2^ (Fig S1A).

The active-zone scaffold proteins displayed more heterogeneous concentration dependencies. Liprinα1–4 and ELKS generally showed low to intermediate enrichment, even at high surrounding densities (Fig 1G and S1A). By contrast, RIM1 and –2 showed enrichment comparable to that of Munc18 and Syntaxin, but their accumulation continued to increase with local protein density without reaching an obvious plateau. Several proteins were not detectably enriched at granule docking sites. NSF and αSNAP showed no detectable accumulation (Fig S1A). Synaptotagmin3 approached a plateau of ∼5 molecules per docking site, but its relative enrichment decreased at local densities above ∼200 molecules µm^−2^. A similar concentration-dependent exclusion was observed for LifeAct, a marker of F-actin. Together, these measurements reveal a selective and quantitatively distinct molecular organization of the exocytotic granule docking site, in which only a subset of exocytotic proteins is locally enriched, and several components approach characteristic molecular occupancies.

### Docking-site proteins differentially affect granule confinement and exocytosis

We next asked whether increasing the abundance of individual docking- and fusion-associated proteins affects granule docking or stimulus-evoked exocytosis. Compared with soluble EGFP, expression of VAMP2 and Munc13 increased exocytosis, while Synaptotagmin-3, ELKS and NSF slightly decreased exocytosis during the 40 s K^+^-stimulation (Fig 2A; pairwise permutation test). The total density of granules at the plasma membrane was increased by expression of VAMP2, Munc18, and NSF, but decreased by Synaptotagmin 3, RIM2, and LifeAct (Fig 2B; pairwise permutation test), indicating that the abundance of secretory machinery proteins affects granule exocytosis and docking. Since primed granules exhibit reduced lateral mobility^35^, we examined whether expression of these proteins also affected the lateral confinement of docked granules, quantified as the mean caging radius during the 10 s preceding K^+^-stimulation (Fig 2C-E). Expression of Syntaxin, Munc13 and CAPS2 significantly decreased the caging radius, indicating increased confinement of membrane-associated granules (Fig 2F). Increased confinement, however, did not consistently predict enhanced exocytosis. Among the proteins that reduced granule mobility, only Munc13 increased the number of exocytotic events, whereas VAMP2 increased exocytosis without detectably increasing granule confinement. Thus, granule confinement and fusion competence can be independently modulated, suggesting that restricting granule mobility at the plasma membrane is not sufficient to enhance stimulus-evoked exocytosis.

**Figure 2.**
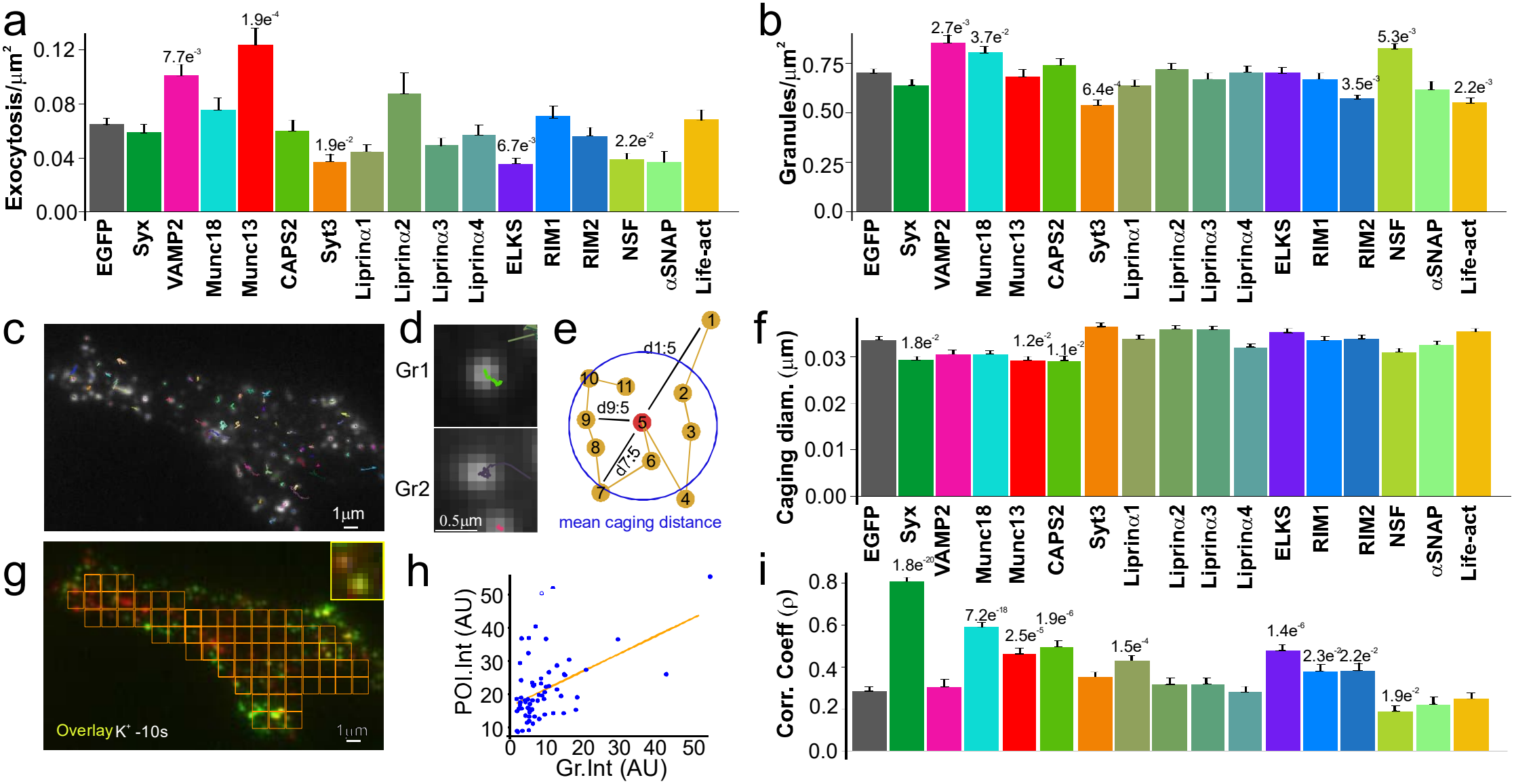
Docking-site proteins regulate granule confinement. **A.** Cumulative exocytotic events per µm² (Exocytosis/µm^2^) during 40 s of K⁺ depolarization, for cells expressing the indicated proteins as in Fig1.H. Statistical significance was assessed using a pairwise permutation test. **B.** Density of membrane-associated granules per μm² (Granule/µm^2^) at the TIRF plane for cells expressing the indicated proteins as in Fig1.H. Statistical significance was assessed using a pairwise permutation test. **C.** Representative TIRF image of the cell footprint showing NPY-mCherry-labelled insulin granules with overlaid trajectories recorded during the 10 s preceding depolarization. Scale bar, 1 μm. **D.** Magnified examples of individual granules and their trajectories. Scale bar, 0.5 μm. **E.** Schematic illustrating the calculation of mean granule caging distance. **F.** Mean granule caging distance (Granule caging(μm)) for cells expressing the indicated proteins as in Fig1H. Statistical significance was assessed using a pairwise permutation test. **G.** Representative cell footprint showing the 12 × 12-pixel regions used to quantify the spatial correlation between granule and EGFP-tagged protein fluorescence. A magnified example of one region is shown on the right (1.32 μm). **H.** Representative scatter plot of protein-of-interest fluorescence intensity (POI.Int) versus granule fluorescence intensity (Gr.Int) for the regions defined in E. The line indicates the fitted relationship used to illustrate the correlation. **I.** Spearman correlation coefficients (Corr.Coeff (ρ)) between local granule and protein fluorescence at the TIRF plane as in Fig1.H. Statistical significance was assessed using a pairwise permutation test.

### Granule-dense membrane regions are enriched in exocytotic and active-zone-associated proteins

Secretory granules were distributed heterogeneously across the plasma membrane, with regions of relatively high and low local granule density (Fig 2E and Fig S1B-C and S2). We therefore asked whether granule-dense membrane regions are associated with a corresponding enrichment of proteins involved in exocytosis and active-zone organization. To quantify this relationship, the cell footprint was divided into 12 × 12 square regions of interest, and the local NPY-mCherry and EGFP-tagged protein fluorescence signals were compared by Spearman correlation analysis (Fig 2G). Soluble EGFP showed a weak positive correlation with the granule signal (ρ = 0.28) and was therefore used as the reference for statistical comparisons. Syntaxin and Munc18 showed strong correlations with local granule abundance, consistent with their enrichment at granule docking sites and with previous observations^6,47^ (Fig 2G; pairwise permutation test). Weaker but significant correlations were observed for the priming factors Munc13 and CAPS2, which are required for efficient granule priming and fusion^14^, as well as for the active-zone-associated proteins Liprinα1, ELKS, RIM1 and RIM2. Thus, membrane regions containing higher densities of secretory granules are preferentially enriched in multiple components of the exocytotic and active-zone machinery.

We independently tested this relationship using a spatial analysis based on granule positions. Granules were segmented and subjected to Voronoi tessellation, such that the area of each resulting polygon provided an estimate of local granule density. Voronoi polygons were classified according to area into high-density (<0.95 µm²), intermediate-density (0.95–3.8 µm²), and low-density (3.8–8.6 µm²) regions (Fig S1B). For each density class, protein enrichment was quantified by comparing its fraction of the total protein fluorescence with the fraction of the cell footprint occupied by that class. This analysis independently identified enrichment of exocytotic and active-zone-associated proteins in granule-dense membrane regions (Fig S1B; pairwise permutation test), whereas no corresponding enrichment was detected in regions of intermediate or low granule density. Notably, heterologous expression of the active-zone-associated proteins did not increase the overall density of membrane-associated granules (Fig 2B). Their preferential localization to granule-dense regions is therefore unlikely to simply reflect increased recruitment of granules to the plasma membrane. Instead, Instead, active-zone proteins may preferentially accumulate at, or stabilize, granule-rich membrane domains.

### SNARE-binding and active-zone proteins stabilize granule docking

We next asked how the molecular composition of a docking site develops when an insulin granule arrives at the plasma membrane, and whether this differs between transient and stable docking events. Newly arriving granules were assigned an arrival time *t* = 0, and the fluorescence of a protein of interest was measured at the granule position, while the granule was followed to determine its subsequent fate. Granules that remained only transiently (10<x<20s) at the membrane were classified as visiting, whereas granules that persisted were classified as docked (>60s, Fig 3A). Spatio-temporal alignment of many events to the time and position of granule arrival allowed us to visualize both granule behavior and accompanying changes in local protein fluorescence (Fig 3B).

**Figure 3.**
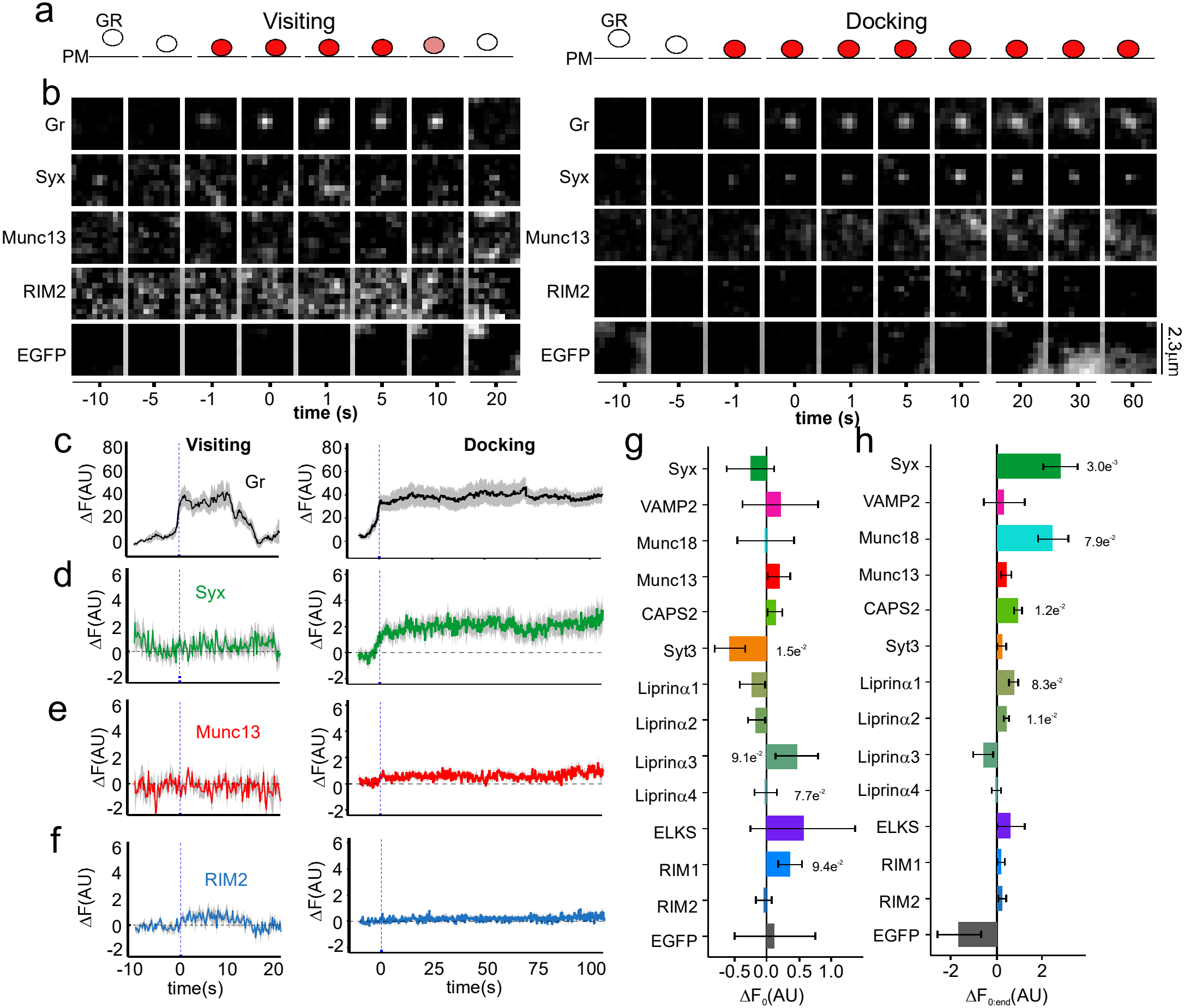
SNARE-binding and active zone proteins stabilize docking. **A.** Schematic illustrating the progression of an insulin granule (Gr) relative to the plasma membrane (PM) following its initial appearance, for granules classified as either visiting or docking as defined in B. Fading indicates the decreasing fraction of granules remaining at the plasma membrane over time. **B.** Montages of averaged scaled images (image=(x-min/max-min).*255) of visiting and docking insulin granules and the indicated proteins, aligned to granule arrival at 0 s, time scale below. Image contrast was adjusted individually to visualize temporal changes in fluorescence intensity. Scale bar, 2.3 μm. **C.** Mean ΔF ± SEM of the granule signal as a function of time, aligned to granule arrival at the plasma membrane (0 s), for visiting and docking granules. **D–F**. Mean ΔF ± SEM of protein fluorescence as a function of time, aligned to granule arrival at the plasma membrane (0 s), for visiting and docking granules: D, Syntaxin (Syx); E, Munc13; and F, RIM2. **G**. Mean ΔF (AU) values of fluorescence intensity 5 to 4 seconds before granule arrival (ΔF₀) for the indicated proteins for docking granules. Statistical significance was assessed using a Wilcoxon test. Syntaxin (Syx: 23 cells; visit, *n* = 10 granules; dock, *n* = 42), VAMP2 (12 cells; visit, *n* = 16; dock, *n* = 9), Munc18 (14 cells; visit, *n* = 7; dock, *n* = 27), Munc13 (9 cells; visit, *n* = 6; dock, *n* = 21), CAPS2 (13 cells; visit, *n* = 5; dock, *n* = 34), Synaptotagmin3 (Syt3; 18 cells; visit, *n* = 5; dock, *n* = 18), Liprinα1 (17 cells; visit, *n* = 7; dock, *n* = 26), Liprinα2 (19 cells; visit, *n* = 11; dock, *n* = 29), Liprinα3 (18 cells; visit, *n* = 11; dock, *n* = 24), Liprinα4 (15 cells; visit, *n* = 7; dock, *n* = 23), ELKS (19 cells; visit, *n* = 12; dock, *n* = 23), RIM1 (17 cells; visit, *n* = 9; dock, *n* = 21), RIM2 (13 cells; visit, *n* = 5; dock, *n* = 21), and EGFP (15 cells; visit, *n* = 8; dock, *n* = 18). **H.** Change of fluorescence intensity (AU) after granule arrival (ΔF_0:end_) for the indicated proteins as in (G) for docking granules. Statistical significance was assessed using a Wilcoxon test.

As expected from their classification, visiting granules disappeared from the plasma membrane after a variable residence time, whereas docked granules persisted throughout the observation period (Fig. 3B-C). Visual inspection of arrival-aligned averages revealed local enrichment of several proteins following granule arrival, with particularly sustained enrichment at stably docked granules (Fig. 3B, D-F and Fig. S3). Two proteins, Liprinα3 and RIM1, were already enriched at future docking sites 5 s before granule arrival (Fig. 3G), and a similar trend was observed for ELKS. To quantify post-docking changes, we compared fluorescence intensity at granule arrival with that after 100 s of stable docking (ΔF₀:end; Fig. 3H). Docking was accompanied by additional enrichment of Syntaxin, Munc18, CAPS2, and Liprins α1 and α2. Similar trends were observed for Munc13 and ELKS, although these changes did not reach statistical significance. EGFP showed negative ΔF₀ values, likely reflecting exclusion by the granule volume. Together, these results indicate that release sites exhibit both pre-existing organization and post-docking maturation, with stable docking accompanied by additional local enrichment of multiple release-site components.

### The core SNARE machinery is surrounded by active zone proteins

We next examined the molecular organization of granule docking sites in living cells. Because individual docking sites are below the diffraction limit, their organization cannot be resolved by conventional TIRF microscopy. We therefore developed a live-cell PALM approach that combines single-molecule localization with spatial averaging across many individual granule docking sites, revealing molecular organization on a spatial scale inaccessible to conventional TIRF microscopy. Granules were labeled with neuropeptide Y–Neon, while proteins of interest were tagged with PAtagRFP or PA-Janelia549. Fluorophores were activated at low density using brief 405-nm laser pulses. Granules were imaged first, immediately followed by single-molecule localization for 5.6 s (35.7 Hz, 20-ms exposure; Fig 4A). Localization errors were 53 ± 23 nm (median ± SD) for PAtagRFP-tagged and 36 ± 24 nm for PA-Janelia549-tagged proteins. Granule positional fluctuations during acquisition time were negligible, with a median displacement of 2.5 ± 2.6 nm (N_Cells_= 52, N_granules_=1097).

**Figure 4.**
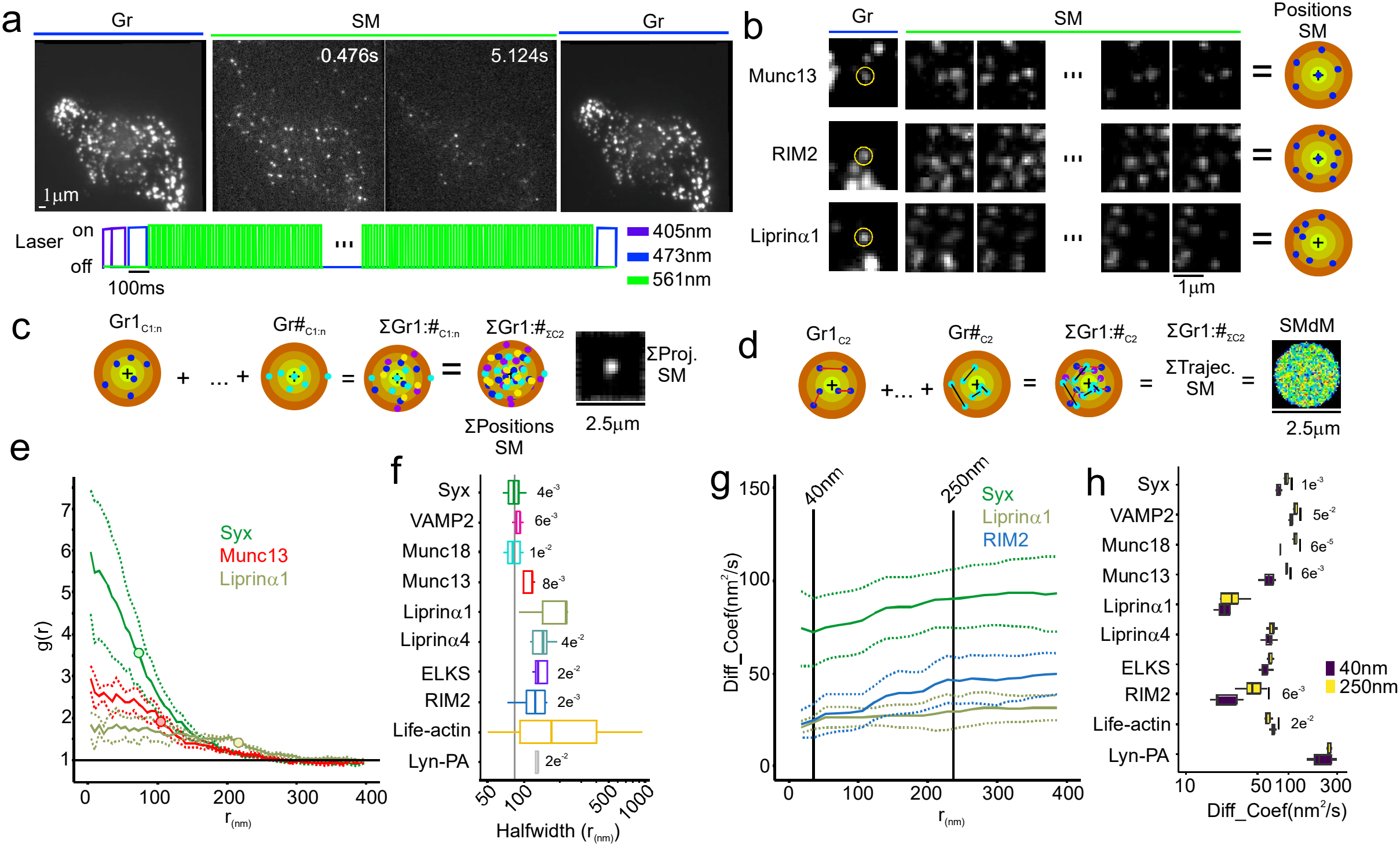
Spatial organization and protein confinement at granule docking sites. **A.** Representative recording sequence of granules (Gr) and single molecules (SM). Scale bar, 1 μm. Schematic of the laser protocol used to record granules and single molecules is shown below. **B.** Representative images of granules and surrounding single molecules, with corresponding schematic representations of molecular positions. Examples are shown for INS1 cells expressing Munc13, RIM2, and Liprinα1. Scale bar, 1 μm. **C.** Schematic illustrating alignment of single-molecule localizations to individual granule centers and subsequent pooling across granules and cells to generate the localization maps used for radial density analysis. **D.** Alignment and pooling of single-molecule displacements, analogous to C, but used to generate SMdM maps. **E.** Mean ± SEM radial density function, *g(r)*, as a function of distance from the granule center for Syntaxin (Syx), Munc13, and Liprinα1. **F.** Half-widths of the radial density distributions for Syx (experiments(e) = 6, Cells(c)=546, Granules(g)=13.955, localizations(l)=1555534), VAMP2 (e= 5, c=401, g=7673, l= 1269028), Munc18 (e= 5, c=417, g=8364, l=669210), Munc13 (e= 5, c=545, g=8509, l=1208584), Liprinα1 (e= 5, c=429, g= 8036, l=2463673), Liprinα4 (e= 6, c= 390, g= 6790, l= 677520), ELKS (e= 5, c= 463, g= 9240, l=1071679), RIM2 (e= 5, c= 476, g= 9729, l= 1357812), LifeAct (e= 3, c=244, g= 3185, l=406577), and Lyn-PAtagRFP (e= 5, c= 354, g= 5524, l= 1175373). Individual radial density distributions are shown in Fig S4. **G.** Mean ± SEM radial diffusion coefficient (Diff_Coef, nm²/s) as a function of distance from the granule center. Vertical lines indicate the positions used for comparison in H. **H.** Radial diffusion coefficients at 35 and 237 nm from the granule center (purple and yellow, respectively) for Syx (localizations(l)= 4133768), VAMP2 (l=3692069), Munc18 (l= 2004677), Munc13 (l= 2927336), Liprinα1 (l= 22692152), Liprinα4 (l= 1951290), ELKS (l= 2947791), RIM2 (l= 3494866), LifeAct (l= 1067440), and Lyn-PAtagRFP (l= 3107796). Statistical significance was assessed using a pairwise permutation test.

Molecules localized within a 1.25-μm radius of each granule were included in the analysis (Fig 4B). Because the number of detected molecules at individual docking sites was too low to generate informative PALM images, molecular positions were aligned to the centers of individual granules and pooled across the many docking sites recorded on each experimental day. This allowed reconstruction of the average protein distribution around docked granules but does not resolve the molecular architecture of individual release sites (Fig 4C-D). From these accumulated localizations, we calculated the radial density function, *g(r)*, relative to the granule center (Fig 4E).

Nine proteins were selected based on their abundance at the docking site (Fig 1E), including SNAREs, active zone, and priming proteins. The radial density function for most of the proteins showed a peak or plateau close to the granule center (0–30 nm; Fig 4E and Fig S4). Syntaxin and Munc18 showed the most compact distributions (Fig 4F), with half-widths of 83 ± 6 nm and 82 ± 6 nm, respectively; the Syntaxin distribution was consistent with previous measurements in chromaffin cells^48^. VAMP2 extended slightly farther from the granule center (89 ± 3 nm), consistent with its location on the granule membrane. In contrast, active-zone and priming proteins occupied progressively larger radial domains: Munc13 (103 ± 11 nm), RIM2 (120 ± 15 nm), ELKS (135 ± 8 nm), Liprinα4 (141 ± 12 nm), and Liprinα1 (181 ± 28 nm).

LifeAct showed the broadest distribution (386 ± 280 nm). Although the limited number of independent experiments (3–6 per protein, ∼50-130 cells/experiment) precluded robust statistical comparisons between proteins, all proteins except LifeAct, and Liprinα1 were significantly enriched around docked granules compared with randomized intracellular distributions (Fig S4; *p* < 0.05, pairwise permutation test). Together, these live-cell measurements reveal a spatial organization of docking sites in which SNARE proteins and Munc18 occupy a compact central domain around the granule, surrounded by progressively broader distributions of priming and active-zone proteins.

### Single-molecule displacement mapping reveals selective protein confinement at the center of docking sites

For most proteins, g(r) reached a maximum or plateau near the granule center, indicating local protein enrichment. We therefore asked whether this enrichment is associated with reduced molecular mobility, consistent with interactions that retain proteins at the docking site. To address this, we used the single-molecule data from Fig 4A–B to perform single-molecule displacement mapping (SMdM)^49^. Molecular displacements within a 2.0-μm radius of the granule center were analyzed and spatially averaged across docking sites (Fig 4D). SMdM maps local molecular mobility from single-molecule displacements, allowing us to determine how diffusion varies with position relative to the docking site. We therefore calculated the average radial diffusion coefficient for each protein as a function of distance from the granule center (Diff_Coef, nm²/s).

Several proteins showed reduced diffusion near the granule center (Fig 4G). To quantify this effect, we compared diffusion coefficients at 35 and 237 nm from the center. All proteins diffused more slowly than the membrane-anchored control Lyn-PAtagRFP (Fig. 4H, left), which also showed modest enrichment around docked granules, consistent with a contribution from nonspecific membrane-associated accumulation. Active-zone and cytoskeletal proteins (Liprinα1, Liprinα4, ELKS, RIM2, and LifeAct) generally showed lower diffusion coefficients than SNARE proteins and associated proteins (Syntaxin, VAMP2, Munc18, and Munc13). Syntaxin, Munc18, Munc13, and RIM2 showed a significant reduction in diffusion at 35 nm compared with 237 nm from the granule center (Fig 4G-H). ELKS and VAMP2 showed a similar trend, although the differences did not reach statistical significance. Liprinα1, Liprinα4, and LifeAct showed no detectable central reduction in diffusion. Notably, Liprinα1 exhibited very low diffusion coefficients at both positions, indicating restricted mobility throughout the analyzed region rather than a selective reduction at the docking-site center. Thus, several docking-site components show an additional, spatially restricted reduction in mobility at the site center, consistent with preferential molecular interactions within this region.

## Discussion

Pancreatic β-cells contain hundreds of docked insulin granules, yet only a subset undergoes fusion in response to stimulation. Understanding what distinguishes these granules from non-fusing docked granules is therefore central to understanding the regulation of insulin secretion. Our results indicate that fusion probability is not associated with a generalized accumulation of exocytotic machinery, but rather with selective enrichment and spatial organization of a limited set of priming and scaffold proteins. These findings support a model in which vesicle fusion emerges from the dynamic assembly of molecularly specialized release sites.

Secretory granules and exocytotic events are spatially organized in both intact islets and cultured β-cells^4,50–52^, where secretion occurs repeatedly at membrane hotspots and granules accumulate in preferred membrane domains^50^. At a larger spatial scale, granule-rich membrane regions were enriched in multiple components of the exocytotic and active-zone machinery, including Syntaxin, Munc18, Munc13, Liprinα, ELKS, and RIM proteins (Fig. S1B-C). Analysis at the level of individual docking sites revealed evidence for both pre-existing organization and post-docking maturation. Several proteins were enriched at future docking locations before granule arrival (Fig. 3G). Following docking, additional enrichment of proteins such as Syntaxin and Munc18 further remodeled the site (Fig. 3H). These observations suggest that release sites are progressively assembled through the interplay of pre-existing membrane organization and granule-dependent molecular remodeling. Broad membrane domains enriched in exocytotic proteins may therefore define preferred zones for granule docking^4,51^, whereas local protein recruitment and reorganization at individual docking sites generate release competence^40^.

Granule confinement provides an independent readout of interactions between docked granules and the surrounding exocytotic machinery. Previous studies have linked reduced granule mobility to progression toward priming^35,53^, and increased expression of Syntaxin, Munc13, and CAPS2 reduced granule movement in the membrane plane. However, confinement was not a reliable predictor of fusion competence. Whereas Munc13 enhanced both confinement and exocytosis, CAPS2 increased confinement without affecting secretion (Fig. 4). Thus, stable docking, confinement, and fusion competence represent related but distinct stages of granule maturation. Reduced mobility likely reflects increased molecular interactions at the docking site^42^, but these interactions alone are insufficient to generate a release-ready state.

Protein copy-number measurements revealed a striking distinction between abundant components of the docking and fusion machinery and proteins associated with release competence (Fig. 1). Syntaxin, Munc18, and VAMP2 were present at several tens of molecules per release site, substantially exceeding current estimates of the number of SNARE complexes required for membrane fusion^54–59^. Syntaxin abundance was similar to previous estimates at secretory granule docking sites^60,61^, and Syntaxin and Munc18 displayed nearly identical abundances and spatial distributions^40,47^. Together with their established interaction, these observations suggest that a substantial fraction of docking-site Syntaxin exists in association with Munc18 and may constitute a reservoir available for subsequent priming reactions rather than productive SNARE complexes^47^. In contrast, comparison of exocytotic and merely docked granules revealed selective enrichment of Munc13, Liprinα1, RIM1, and RIM2 at fusion-competent release sites (Fig. 1G-H), indicating that release competence is associated with relatively small changes in a restricted subset of proteins rather than a general increase in exocytotic protein abundance.

The selective enrichment of Munc13 was particularly notable. Comparison of exocytotic and merely docked granules revealed increased Munc13 enrichment at fusion-competent release sites (Fig. 1G-H), consistent with previous observations that Munc13 recruitment accompanies priming^37^. Protein copy-number measurements further indicated that exocytotic granules contain only approximately six Munc13 molecules per release site (Fig. 1H). Munc13 also displayed reduced mobility near the granule center (Fig. 4), suggesting incorporation into a relatively stable molecular assembly. Although these measurements do not establish a fixed stoichiometry between Munc13 and productive SNARE complexes, they indicate that relatively few Munc13 molecules are associated with a substantial increase in release probability. Protein abundance varied substantially between individual release sites, indicating considerable molecular heterogeneity. Nevertheless, fusion competence was associated with reproducible enrichment of a limited subset of priming and scaffold proteins. These observations support the idea that release competence is regulated by a limited number of Munc13 molecules acting within a larger assembly of docking and fusion proteins. Active-zone proteins appear to provide an organizational framework for the priming machinery. Liprinα1, RIM1, and RIM2 were selectively enriched at fusion-competent granules (Fig. 1G-H), while several active-zone proteins were also enriched within granule-rich membrane domains (Fig. S1B-C). Together with the considerable variability observed between individual docking sites, these results indicate that release sites exist in multiple molecular states that differ in their probability of supporting exocytosis^62^. RIM is particularly well positioned to couple priming and secretion through interactions with Rab3, Munc13, and voltage-gated Ca²⁺ channels^21,22,30,63^, whereas ELKS and Liprinα contribute to the assembly of cortical scaffolds that organize the exocytotic machinery^4,23–25,51,64^. Although our experiments do not resolve individual multiprotein complexes, the combined enrichment, copy-number, and mobility measurements support a model in which active-zone proteins help establish docking-permissive membrane domains while locally coordinating recruitment and stabilization of the priming machinery at individual release sites. Active-zone proteins may therefore help establish cortical secretion domains that concentrate docking and exocytotic machinery while locally coordinating recruitment and stabilization of the priming machinery at individual release sites.

Live-cell single-molecule measurements revealed a hierarchical organization of release sites (Fig. 4). Syntaxin and Munc18 occupied the most compact domain surrounding docked granules, with enrichment largely confined to within ∼50–100 nm of the granule center, whereas priming and active-zone proteins extended over progressively larger radial distances reaching ∼150–250 nm from the granule center. Consistent with this organization, Syntaxin, Munc18, Munc13, and RIM2 displayed reduced mobility near the granule center (Fig. 4), identifying a central region enriched in exocytotic proteins and protein-protein interactions. Although these measurements represent population averages rather than the architecture of individual release sites, they nevertheless indicate a non-random molecular organization in which proteins occupy distinct spatial domains. This arrangement is consistent with a model in which a compact core fusion apparatus is embedded within a broader priming and scaffold network that coordinates release-site assembly and function^40,48,65^. An additional feature of the release site was its pronounced heterogeneity. Copy numbers varied substantially between individual docking sites, even within the same cell (Fig. 1). Despite this variability, fusion-competent granules were distinguished by relatively modest but consistent increases in Munc13, Liprinα1, and RIM proteins. These findings suggest that release competence is not determined by absolute protein abundance alone, but by selective changes in a limited subset of regulatory proteins within a highly heterogeneous molecular environment.

Together, our findings support a model in which insulin granule release sites are dynamically assembled molecular domains (Fig. 5). Active-zone proteins establish membrane domains that favor granule docking, whereas local enrichment and reorganization of exocytotic proteins at individual docking sites promotes site maturation and acquisition of fusion competence. Within these sites, a compact central domain enriched in Syntaxin, Munc18, and Munc13 is embedded within a broader network of priming and scaffold proteins that extends several hundred nanometers from the granule center (Fig. 4). Fusion competence is associated with selective enrichment of a limited set of priming and scaffold proteins rather than broad changes in the abundance of exocytotic components. The probability of vesicle fusion therefore emerges from the quantitative composition, spatial organization, and dynamic remodeling of proteins at individual release sites.

**Figure 5.**
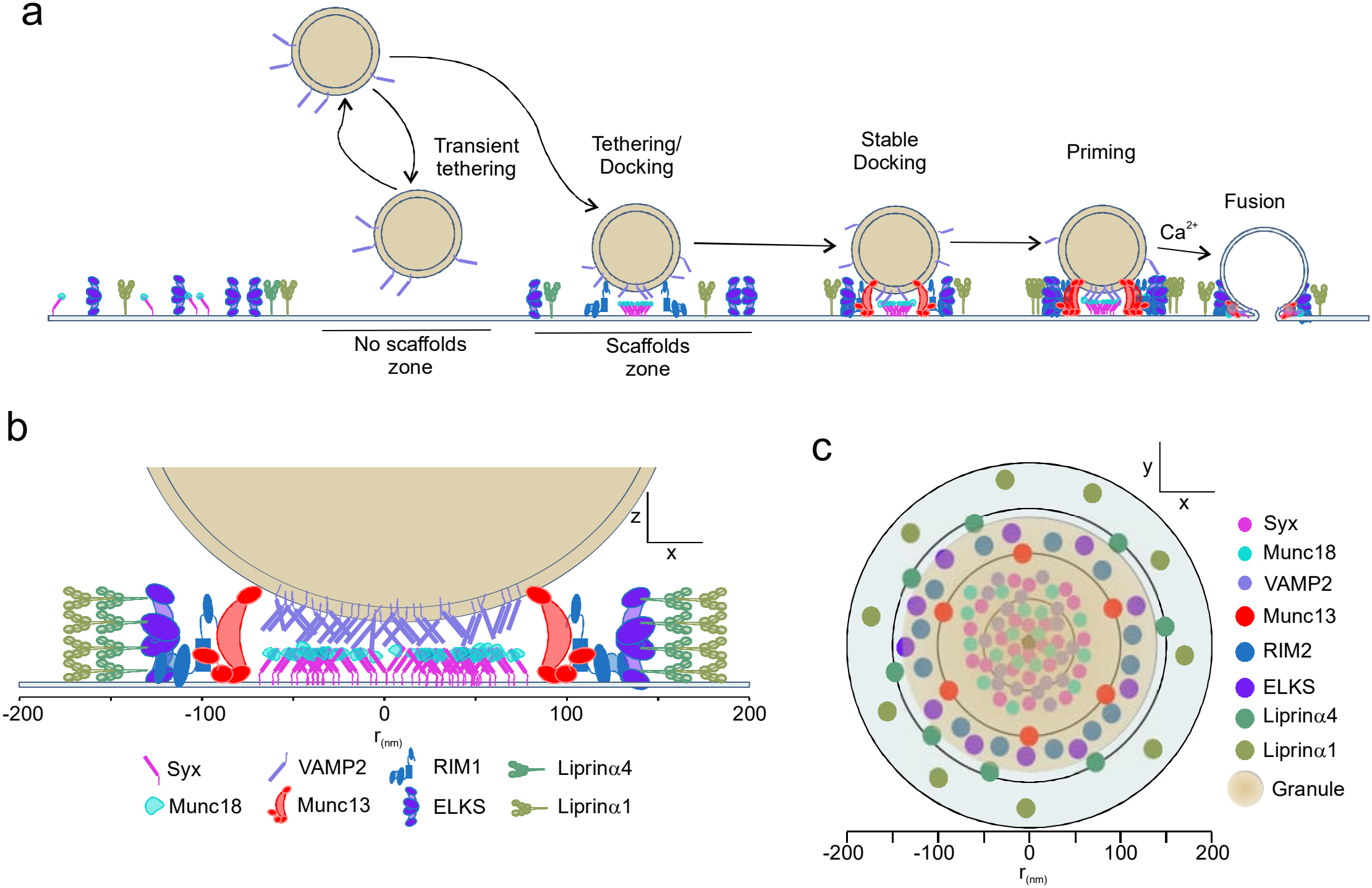
Structural model of insulin granule contact site. **A.** Step sequence of granule release site preparation for fusion **B.**Transversal view of the contact side model for a primed granule. **C.** view from above of a primed granule contact side.

### Limitations of the study

Several limitations should be considered when interpreting these findings. First, the experiments rely largely on transient expression of fluorescently tagged proteins. Differences in expression level may influence molecular accumulation and organization, and absolute copy numbers may therefore differ from those at endogenous protein levels. Second, protein copy numbers were estimated from EGFP fluorescence using single-molecule calibration. These estimates assume comparable fluorophore brightness and fluorescence efficiency in the calibration and docking-site measurements and may be affected by fluorophore maturation, local environment, and, for proteins such as VAMP2, compartmental pH. Third, the PALM and SMdM analyses rely on spatial averaging across many granules because the number of detected molecules at individual docking sites is insufficient to reconstruct their organization independently. The resulting maps therefore represent average protein distributions and cannot establish whether every docking site has the same molecular architecture. Finally, enrichment, co-localization, recruitment, and reduced molecular mobility can identify spatial and functional associations but do not by themselves demonstrate direct protein-protein interactions. The molecular relationships proposed here should therefore be regarded as a framework for interpreting the organization of the release site rather than a complete structural model.

## METHODS

### Cells

INS1 cells, clone 832/13, were provided by H. Mulder, Lund University, Malmö, Sweden, and maintained in RPMI 1640 (Invitrogen) containing 10 mM glucose and supplemented with 10% fetal bovine serum, streptomycin (100 µg ml⁻¹), penicillin (100 µg ml⁻¹), 1 mM sodium pyruvate, and 50 µM 2-mercaptoethanol. Cells were maintained at 37°C and 4.9% CO₂. For imaging experiments, cells were plated on poly-L-lysine-coated coverslips and transfected using Lipofectamine 2000 (Invitrogen) with 0.4 µg DNA at a DNA:Lipofectamine ratio of 1:0.8 in Opti-MEM (Gibco). Cells were imaged 24–48 h after transfection. Halo-tagged proteins were labeled with PA-JF549 for 20 min, followed by three washes with PBS before imaging.

### Solutions

The bath solution for microscopy experiments contained (in mM) 138 NaCl, 5.6 KCl, 1.2 MgCl_2_, 2.6 CaCl_2_, 3 or 10 D-glucose, 10 HEPES, 0.2 Diazoxide, and 0.2 forskolin, pH 7.4 adjusted with NaOH. Cells were continuously warmed at 32°C. For the high potassium solution 75mM of NaCl was exchanged for KCl in the bath solution.

### Plasmids

NPY-mCherry, Syntaxin-1-EGFP, VAMP2-EGFP have been described in Barg et al. (2010)^65^. CAPS2-EGFP have been described in Kabachinski et al (2013)^14^. NFS-EGFP, and αSNAP-EGFP were kind gifts from Wolfhard Almers. Venus-Liprinα1, Venus-Liprinα2, Venus-Liprinα3, and EGFP-Liprinα4 were kind gifts from Dr. Pascal S. Kaeser. For this project, Liprinα1, Liprinα2, and Liprinα3 were subcloned into pEGFP-C1 to get EGFP-Liprinα1, EGFP-Liprinα2 and EGFP-Liprinα3. cDNAs coding for Synaptotagmin3 (GeneBank NM_019122), RIM1 (NM_053270) and RIM2a (NM_053945.2) were all cloned into pEGFP-N1 to get the plasmids Synaptotagmin3-EGFP, RIM1-EGFP and Rim2a-EGFP. EGFP-ELKS was a kind gift from Toshihisa Ohtsuka and PAtagRFP-ELKS was obtained by replacing EGFP with PAtagRFP. In the Lyn-PAtagRFP construct, the amino terminal of Lyn (aa 1-15, MGCIKSKGKDSAGAD) was cloned into the amino-terminus of PAtagRFP. These fifteen amino acid peptides contain the SH4 domain of Lyn including sites for myristoylation and palmitoylation. Syntaxin1-PAtagRFP, VAMP2-PAtagRFP and Munc18.1-PAtagRFP were designed by exchanging EGFP for PAtagRFP. NPY-Halo, Munc13-1-Halo, RIM2-Halo and Halo-Liprina1 were obtained by exchanging EGFP for Halo. LifeAct-HALO was a gift from Klaus Hahn (Addgene plasmid #193328).

### TIRF Microscopy

Cells were imaged using a custom-built lens-type total internal reflection (TIRF) microscope based on AxioObserver D1 microscope with an x100/1.46 objective (Carl Zeiss). Excitation was from two DPSS lasers at 561 nm and 473 nm (Cobolt, Göteborg, Sweden), controlled by an acoustic-optical tunable filter (AOTF, AA-Optp, France) and using dichroic Di01-R488/561 (Semrock), the emission light was separated onto the two halves of a sCMOS camera (Prime 95B, Teledyne photometrics) using an image splitter (Dual view, Photometrics) with a cutoff at 565nm (565dcxr, Chroma) and emission filters (FF01-523/610, Semrock; and ET525/50m and 600EFLP, both from Chroma). Scaling was 110nm per pixel (sCMOS camera). For color channel registration, polystyrene beads (diameter 100 nm, Molecular Probes, Eugene, OR, USA) attached to a coverslip were imaged once per experimental session and used as input for an algorithm that shifted, rotated, and shrank the red image accordingly (ΔXY_error_ 7.6 +/- 1.2 nm). Local stimulation was done using a pulled glass pipette (similar to a patch clamp electrode) that was placed near the recorded cell. Solutions were then ejected by computer-controlled air pressure. The laser power was confirmed daily using a Si-sensor Power Meter (400-1100nm, 10nW-200mW, Thorlabs).

### Protein enrichment at granule docking sites

The local excess of the protein of interest at the granule docking site was measured as described previously^65^. Briefly, granules well-separated from other granules and the edge of the cells were located, and for each location, the average fluorescence in a centered circle (*c*, 0.33µm diameter) was subtracted from the fluorescence in a surrounding concentric annulus (*a,* 0.55 µm diameter), see Fig 1C-D. The difference (c-a=*ΔF)* corresponds to the fluorescence that is specifically associated with the granule location. Local protein expression, unaffected by any granule presence, was obtained by subtracting the annulus value *a* with a background value outside the cell (*a-bg=S*). Since *ΔF* reflects molecules affected by the granule, and *S* the surrounding pool of free/unbound molecules, the fraction *ΔF/S* can, at low *S* values,be interpreted as the protein’s affinity for the granule site.

### Estimation of protein copy numbers

To estimate the average copy number of a labeled protein at the docking site, *ΔF* values were converted to copy number using the fluorescence of single EGFP molecules, measured at identical imaging conditions and quantified as average *ΔF* (Fig 1E). For each experimental day, syntaxin1-EGFP was expressed in INS1 cells using a minimal promoter (ΔCMV) to achieve single molecule density. Single syntaxin1-EGFP molecules were detected and tracked in MATLAB using TrackNTrace^66^. A custom script was then used to extract the bleaching step amplitude (*ΔΔF*) of each molecule in a circle *c* that followed the track. The center of a Gaussian fit to the bleaching amplitude histogram (Fig 1.E) was taken as the intensity of a single EGFP molecule (ΔF_EGFP_). The *ΔF* values for labeled proteins were then converted to copy numbers (n) using the formula: n=ΔF/((ΔF_EGFP_/(exp1*LP1)) * (exp2*LP2)), where exp are the exposure times, and LP the laser powers for single-molecule (1) and exocytosis recordings (2). Similarly, *S* values were converted into molecule densities using the formula ΔF2 was calculated for 1µm^2^, then S was normalized by this constant with the following formula Molecules/µm^2^= S/(Constant*( Area.ΔF1/1µm2)). Copy-number estimates assume similar fluorophore maturation and detection efficiencies across constructs and should therefore be regarded as approximate molecular occupancies.

### Exocytosis quantification

Exocytosis of single granules was identified manually based on the characteristic rapid (1-2 frames) loss of the granule marker fluorescence. The cumulative number of events in a cell was then normalized by the footprint area. Docked granules in the same cells that did not undergo exocytosis (“failures”) were used as a control for molecules copy number quantifications.

### Protein enrichment in granule-dense areas

Cell footprint and background area were selected manually and saved using Fiji^67^ (imageJ) for subsequent analysis with custom-written macros. For protein and granule correlation, the image is divided in 12x12 pixels square areas (Fig 2G). First, the program select areas inside the cell footprint by measuring the mean intensity of those areas in a binary mask of the cell’s footprint. Areas with mean 255 AU were selected. The selected areas were used to measure the mean intensity minus background signals for the granule and EGFP-tagged protein signals (Fig 2H). The resulting matrix was saved in a “.csv” file to later to later be analyzed in R. Each cell spearman correlation was calculated with the “cor.test()” function, followed by a permutated test (perm=10.000) to confirm that p values were not to random chances. For enrichment in granules dense areas, the macros detected insulin granule locations using the “Find Maxima…” function, followed by Voronoi segmentation (Fig S1B). Each resulting polygon was classified according to its area (<0.95, 0.95–3.8, and 3.8–8.55 μm²). Background-subtracted integrated intensity of the protein channel (Int) was measured within each polygon category and normalized by area using the formula: Ratio Signal= (Int.Category/Int.total)/(Area.Category/Area.Cell). All the proteins were compared to the EGFP ratios for statistical analysis.

### Granule caging distance

To measure the mean caging distance, Insulin granules were tracked using TrackNTrace^66^ (MATLAB) during 10 seconds at resting conditions. The caging distance was calculated as the mean difference between the median granule position within one-second windows and the position of the granule at each frame during that interval (Fig 2D-E). The average of the mean caging distances was reported for each cell. All proteins were compared against EGFP for statistical analysis.

### Super-resolution protein densities and single-molecule displacement mapping (SMdM) at the docking site

Living INS1 cells expressing NPY-Neon and proteins labeled with PAtagRFP or Halo were imaged using a TIRF microscope. All fluorophores were initially bleached for 10 seconds with a high-power 561 nm laser (∼10 mW) before acquisition. Cells were then exposed to a 405 nm laser to activate a low density of fluorophores, followed by two frames (100 ms each) recording the granule positions using a 473 nm laser. Single molecules were subsequently acquired with the 561 nm laser at high power (∼100 mW) for 200 frames at 35.7 Hz. After single-molecule acquisition, granule positions were recorded again (Fig 3A). A total of 50–100 cells were sampled per experiment.

Subpixel localization of granules and single molecules was performed using TrakNTrace^66^. A custom MATLAB script was used for analysis. Granules that moved more than 44nm during single-molecule recording, as well as single-molecule locations with intensities exceeding twice the median value or with poor Gaussian fits, were excluded from analysis. Molecule locations within 1.25 µm of a granule during the experiment were used to calculate radial density functions and to estimate localization error^68,69^ (Fig 4B-C). We determined the half-width from the maximum of g(r) to g(r) = 1, corresponding to a random distribution, and combined this measure with the inverse amplitude of g(r) for statistical comparison.

For randomized granule positions, Delaunay triangulation was performed on the actual granule positions, and new random locations were assigned within the resulting triangles. Granule “shaking” measurements were obtained by recording granules instead of single molecules, and the displacement between consecutive frames at 35.7 Hz was used to quantify movement. For single-molecule displacement mapping (SMdM), Location matrices were made as before but within 2 µm from the granule center and analyzed as described in Xiang, et al (2020)^49^. Molecule locations were organized such that each granule was considered separately, preventing the pairing of locations from different granules. The resulting maps were loaded into Fiji, and diffusion coefficients were extracted using the “radial profile” plugin.

### Docking Analysis

For docking analysis, cells expressing NPY–Halo and the EGFP-tagged protein of interest were preincubated for 30 min in EC buffer containing 3 mM glucose. NPY–Halo was subsequently labeled with JF552 for 20 min and washed twice with PBS. Individual cells were then imaged by TIRF microscopy for 5 min at an acquisition rate of 5 Hz in the presence of 200 μM diazoxide to prevent secretion, at 35 °C. Granules arriving at areas where they will be easily distinguished from their neighbors were taken in the analysis. Granules with residence times 10<x<20 s were classified as visiting, whereas those remaining for >60 s were classified as docked. Granules with intermediate residence times were excluded from the comparison. Two regions of interest per granule were used in the analysis, the first to mark the place of the granule arrival and the second to mark the place of granule retrieving or the position of the granule at the end of the video. Granules with a position difference < 3 pixels (0.33 μm) between arrival and last position were selected to the analysis. The granule enrichment of the proteins, ΔF values, changes over time were plotted using the last ROI values. Nonparametric Wilcox test was used for statistical significance of ΔF_0:end_ between the granule categories.

### Statistical analysis

For all data, we tested for normal distribution of the residuals and homogeneity of variance. If these assumptions were met, parametric t-test, ANOVA, or two-way ANOVA were used to test for differences based on the number of factors to test. If the assumptions were not met, the data was tested with permutated t-test, permutated ANOVA, and permutated two ways ANOVA. R-studio was used to conduct all tests, and the following packages were utilized: stats, CAR, cowplot, ggplot2, tidyverse, broom, ggfortify, caret, wPerm, rcompanion, RVAdememoire, devtools, rstatix, corrplot, MKinfer, Stringr, readxl, Rcolorbrewer, TSDT, dplyr, lmPerm, rcompanion, ggpubr, DescTools, multcomp, matrixstats and broom. P values of <0.05 were considered significant.

## Acknowledgment

We thank Pascal Kaeser (Harvard), Toshihisa Ohtsuka, and Mica Ohara-Imaizumi (Kyorin University) for sharing expression plasmids, and Ke Xu (UC Berkeley) for sharing the SMdM analysis scripts. Funding was provided by the Swedish Science Council (Vetenskapsrådet), NovoNordisk Foundation, the Swedish Diabetes Foundation (Diabetesfonden), the Swedish Child Diabetes Foundation (Barndiabetesfonden), Diabetes Wellness Network Sweden, the strategic initiative EXODIAB, and the Ernfors Family Foundation.

## Author Contributions

SE: Conceptualization, investigation, formal analysis, writing-draft, software, JS: generation of molecular tools, EC: docking experiments, SB: Conceptualization, resources, supervision, funding acquisition, writing-draft, reviewing, editing. All authors approved the final version.

## Supplementary information

**Supplementary Figure 1.**
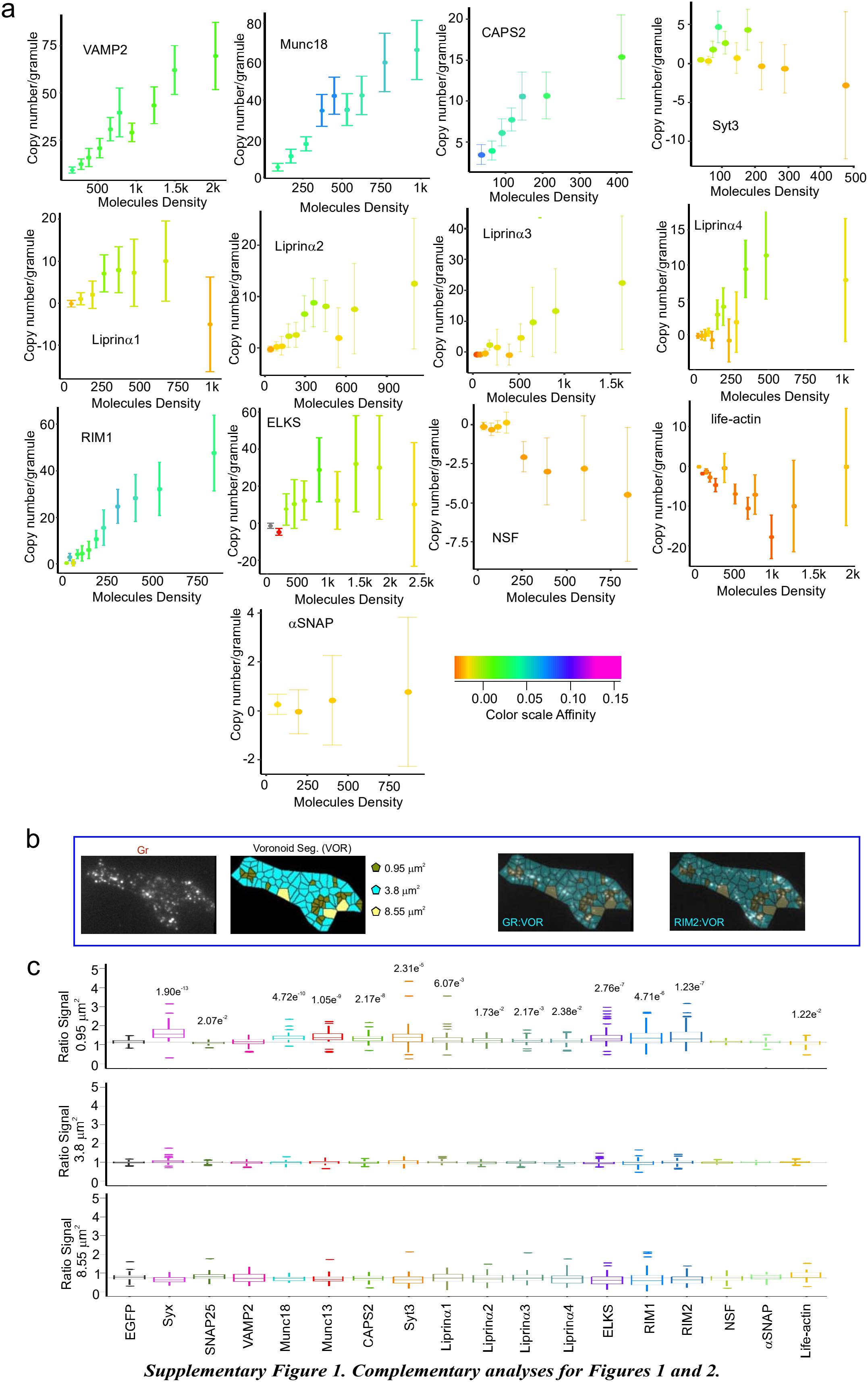
Complementary analyses for Figures 1 and 2. **A.** Copy number (mean ± SEM) versus molecule density plots with ΔF/S values color-coded, binned every 15 granules by local molecule density, for VAMP2, Munc18, CAPS2, Syt3, Liprinα1, Liprinα2, Liprinα3, Liprinα4, RIM1, ELKS, NSF, LifeAct, and αSNAP **B.** Blue box: Voronoi segmentation (VOR) of granules from the same cell, showing granule density categorization and overlap with granules (GR: VOR) and RIM2 (RIM2: VOR), as in Fig2.A. **C.** Quantification of signal enrichment over granule density categories (boxplot, Pairwise Permutation Test) for the 0.95 μm², 3.8 μm² and 8.55 μm² categories, corresponding to the experiments in Fig 2A.

**Supplementary Figure 2.**
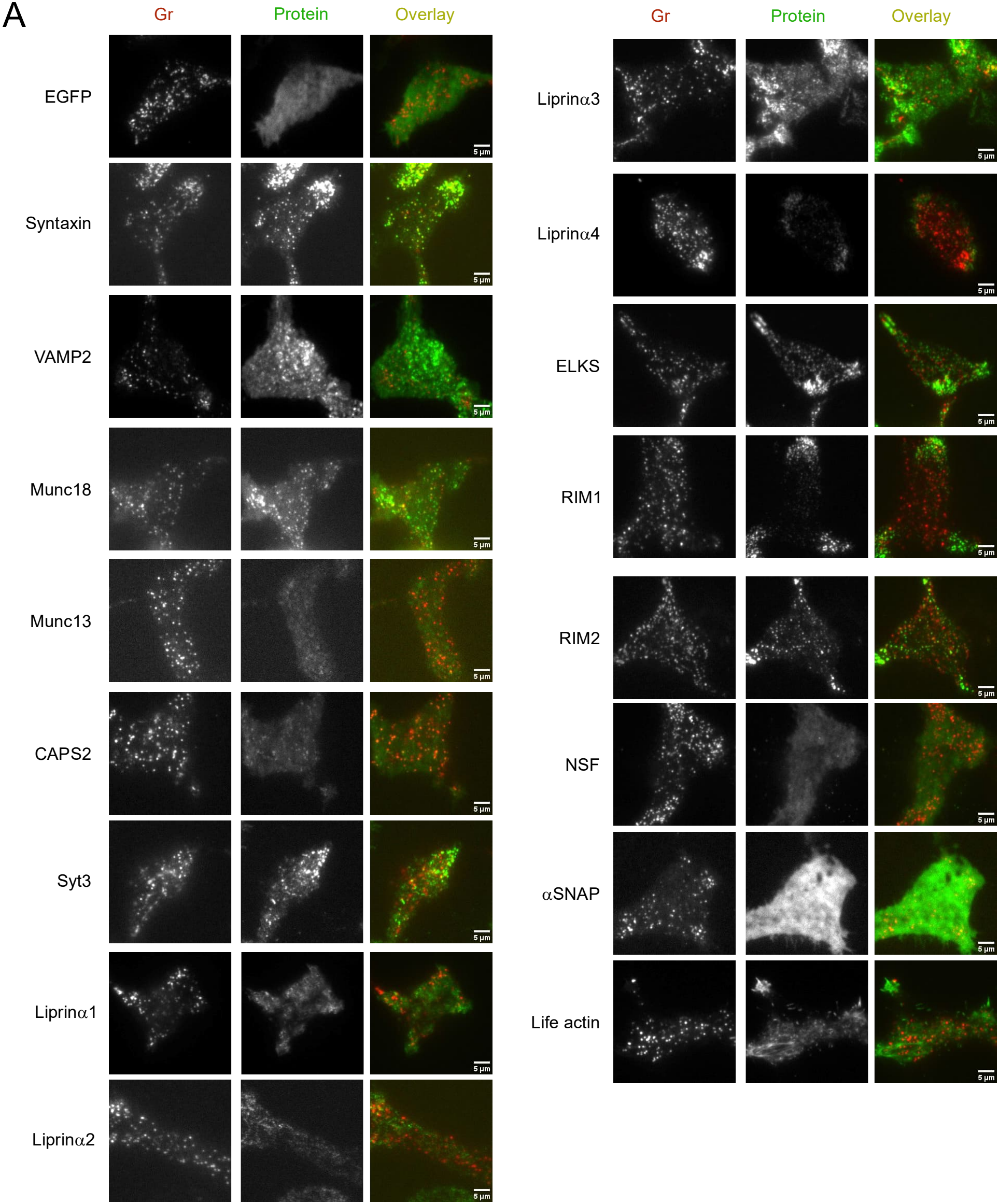
Complementary data to Fig1 & 2. **A.** Representative TIRF images for all tested proteins.

**Supplementary Figure 3.**
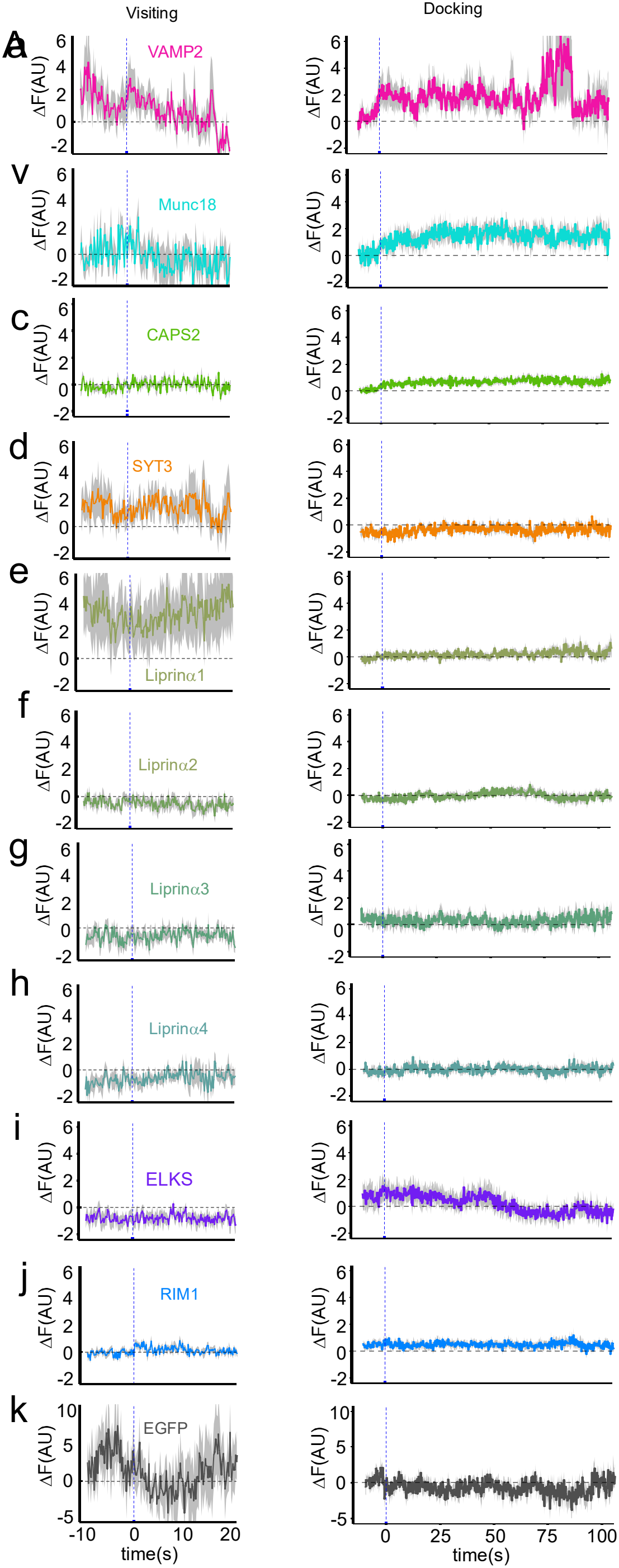
Complementary analysis to Fig 3. **A-K**. Mean ± SEM ΔF value over time aligned to granule arrival (0s) for visit and dock granules signal. A. VAMP2, B. Munc18, C. CAPS2, D. SYT3 (Synaptotagmin3), E. Liprinα1, F. Liprinα2, G. Liprinα3, H. Liprinα4, I. ELKS, J. RIM1, and K. EGFP.

**Supplementary figure 4.**
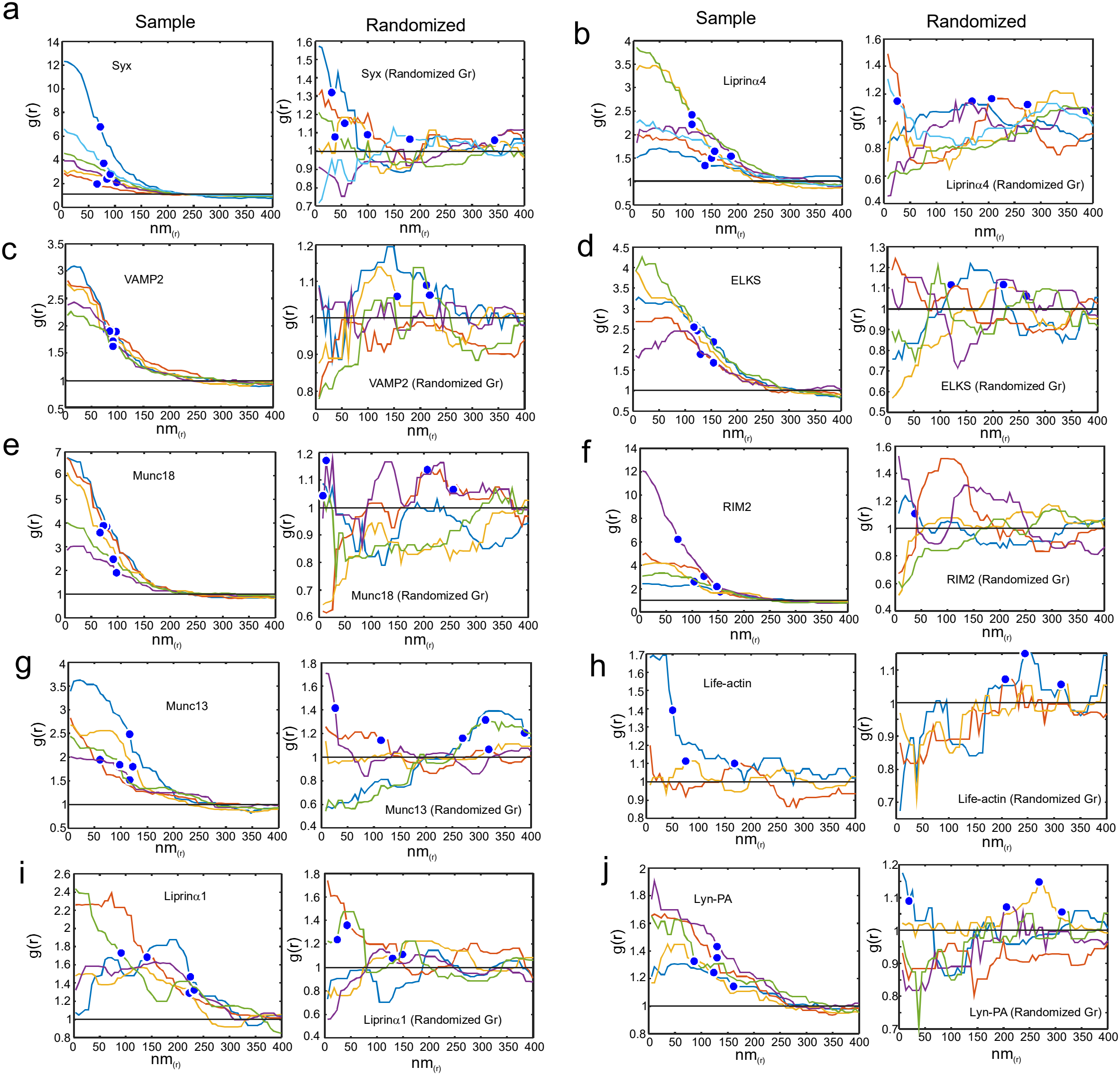
Complementary analysis to Fig 4. **A-J.** Radial density functions for all tested proteins at granule positions and at randomized positions (Randomized GR). A single-color line represents single repetition. A. Syntaxin (Syx), B. Liprinα4, C. VAMP2, D. ELKS, E. Munc18, F. RIM2, G. Munc13, H. Life-actin, I. Liprinα1, and J. Lyn-PAtag.

